# nf-core/oncoanalyser: a Nextflow pipeline for comprehensive cancer DNA and RNA analysis

**DOI:** 10.64898/2026.12.04.771268

**Authors:** Stephen C. Watts, Luan Nguyen, Charles Shale, Rayan Hassaine, Reece Jones, Peter Priestley, Oliver Hofmann

## Abstract

**Summary:** We present oncoanalyser, an nf-core pipeline that implements and coordinates the Hartwig Medical Foundation WiGiTS toolkit, running its more than 20 tools as one comprehensive analysis of cancer DNA and RNA sequencing data. Users provide a samplesheet and choose an analysis mode, sequencing platform and reference genome, and oncoanalyser determines from the samplesheet whether the analysis is tumour-normal or tumour-only and whether it includes RNA, configures each tool accordingly and applies recommended defaults to all other parameters. Any setting can be overridden down to individual tool arguments. Each release pins every tool, container and reference file, so analyses with the same release use the same software and data. Analyses can start from pre-aligned data or earlier results, and each task’s commands, logs and software versions are recorded. We demonstrate oncoanalyser on the SEQC-II HCC1395 tumour-normal cell line pair, the dataset of its full-size release test. With default settings, a single run on the DNA and RNA FASTQ files from the cell lines completes every stage and produces the expected outputs.

**Availability and implementation:** The oncoanalyser pipeline is freely available under the MIT licence at https://github.com/nf-core/oncoanalyser, with documentation at https://nf-co.re/oncoanalyser.

## 1 Introduction

Interpreting tumour DNA and RNA sequencing data draws on many analyses, from variant calling and copy number estimation to immune, viral and expression profiling. The Hartwig Medical Foundation WiGiTS toolkit addresses these analyses with a set of open-source tools designed to work together to comprehensively characterise tumour genomes and transcriptomes with a sequencing platform-agnostic approach [1]. Its tools are layered, with each building on the outputs of others, so a correct analysis depends on the inputs, order and settings of every step.

The breadth and deep integration of the WiGiTS toolkit are its strength, but they also bring considerable complexity in configuration and execution. Running the toolkit means coordinating more than 20 software tools, hundreds of parameters and many reference files, all of which must be carefully managed over several analysis modes. Managing this by hand becomes impractical for large cohorts, for studies spanning several institutions, when analyses are repeated after methods change, and in clinical laboratories, where each analysis must run with validated, documented settings to meet accreditation requirements [2].

These challenges motivate the development of a dedicated pipeline that abstracts the complexity of the toolkit into a small number of user-facing choices (samples, mode, sequencing platform, reference genome and execution environment), leaving every other setting at a recommended default that users can still change. Such a pipeline must also be reproducible and portable, because differences in software and system libraries alone can change results across computing environments [3]. Results from different institutions can only be combined if the analysis is repeatable, runs the same way in every supported environment and applies the same methods to data from each sequencing platform. Workflow managers such as Nextflow, with packaged and containerised software, make analyses portable and reproducible [4–6], and nf-core adds community standards for building, testing and distributing pipelines [7, 8].

Here we describe oncoanalyser, the nf-core pipeline that runs WiGiTS as one analysis from sequencing data to reports, and how its design provides this abstraction, reproducibility and portability. The oncoanalyser pipeline is developed in collaboration with Hartwig Medical Foundation and is the recommended way to run WiGiTS [9]. The WiGiTS methods themselves, and their ability to process data from different sequencing platforms, are described in a companion preprint [1]. We demonstrate oncoanalyser on a well-characterised tumour-normal reference pair that also serves as its full-size release test, showing that a single run from FASTQ with default settings completes every stage and produces the expected outputs for this cell line.

## 2 Implementation

### 2.1 Design overview

Implemented in Nextflow DSL2, oncoanalyser follows nf-core community standards and requires Nextflow 25.10.4 or later. Its logic is organised into 36 local subworkflows, each covering one analysis stage, setup task or report by calling the corresponding set of processes (Figure 1A). These are shared across analysis modes, so a stage such as read alignment or small variant calling is implemented once and reused where needed. An analysis is defined by a samplesheet, a mode and a reference genome, together with parameters such as the sequencing platform and execution profile (Figure 1B, Section 2.2). All other settings have recommended defaults, and each can be overridden through configuration files. Beyond the WiGiTS toolkit, oncoanalyser adds read alignment and facilitates processing of unique molecular identifiers (UMIs) (Section 2.3), software and reference data provisioning (Sections 2.4 and 2.5), entry from earlier results (Section 2.2), and execution and provenance records (Section 2.6).

**Figure 1.**
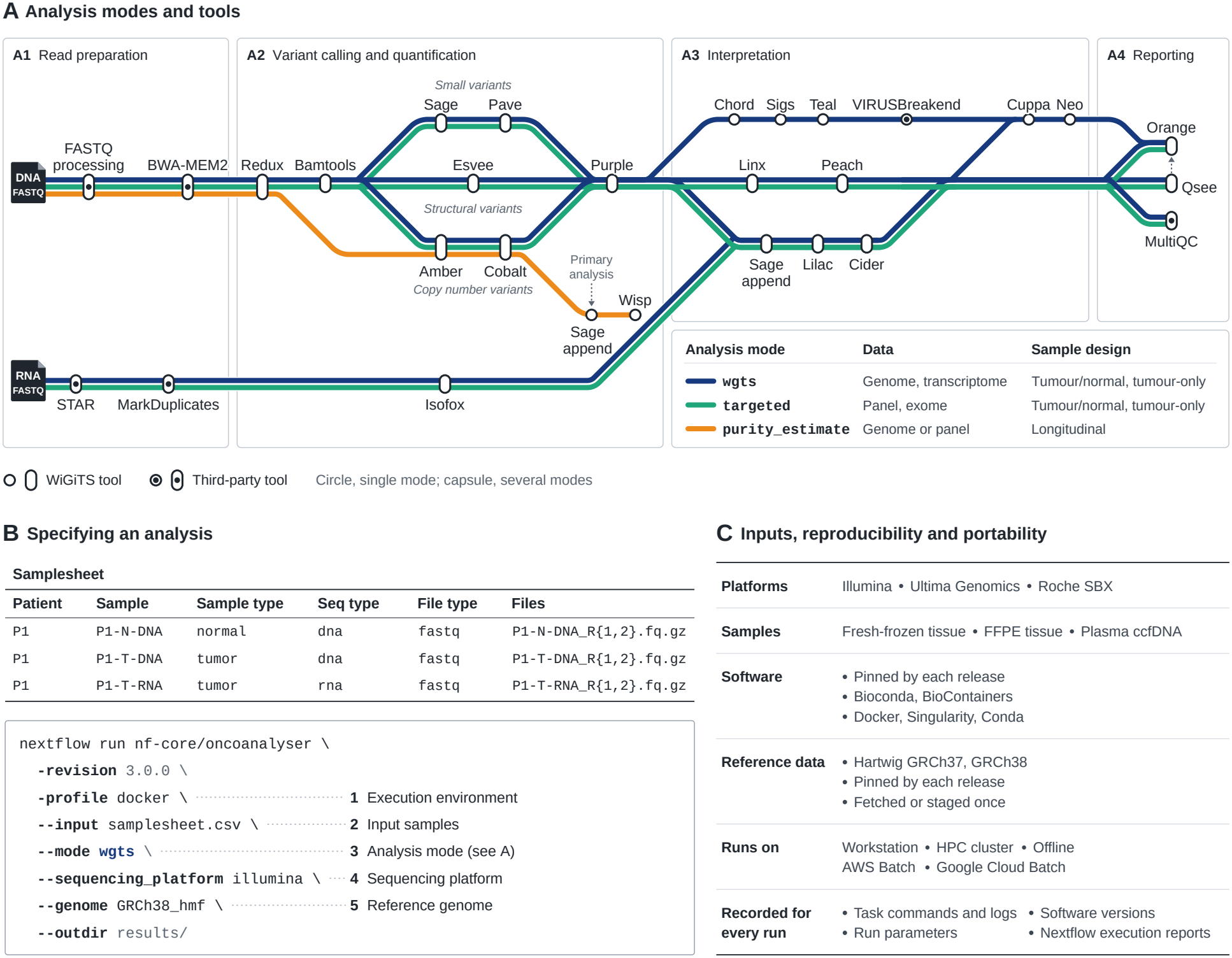
Overview of oncoanalyser. (A) Tools run in each analysis mode, from FASTQ input to reports. Each coloured line is an analysis mode and each station is a tool, grouped into read preparation (A1), variant calling and quantification (A2), interpretation (A3) and reporting (A4). Lines show which tools run in each mode rather than data flow between adjacent stations, and the order of stations does not strictly imply execution order. In `purity_estimate`, Amber and Cobalt run only for whole-genome data, and Sage append and Wisp use results from a primary analysis of the same patient. (B) An analysis is specified by a samplesheet, shown schematically, and a command that sets the execution environment (1), input samples (2), analysis mode (3), sequencing platform (4) and reference genome (5). All other settings take recommended defaults, which configuration files can override down to individual tool arguments, and outputs of earlier runs can also be supplied as inputs. (C) Supported sequencing platforms and sample types, provisioning of pinned software and reference data, execution environments and the information recorded for every run. Sample types are those the WiGiTS toolkit has been applied to [1]. Tools, versions and modes are listed in Supplementary Table S1.

Three analysis modes are available (Figure 1A):

- `wgts` analyses whole-genome and transcriptome data.
- `targeted` analyses panel or exome data.
- `purity_estimate` quantifies tumour fraction in longitudinal samples, including ctDNA, using an earlier analysis of the same patient.

Two further modes, `prepare_reference` and `panel_resource_creation`, stage reference data and run the WiGiTS procedure that generates resources for custom panels, respectively.

### 2.2 Specifying and configuring an analysis

Samples and their input files are described in a samplesheet (Figure 1B) that groups samples by patient and analysis, so one run can process one patient or many in parallel. Each sample has a sample type (tumour, normal or transplant donor) and a sequence type (DNA or RNA), which together determine whether an analysis is tumour-only or tumour-normal, with or without tumour transcriptome data. A donor sample, for example after bone marrow transplantation, provides a second normal so that germline variants of both the patient and the donor are removed.

Analyses typically start from FASTQ, BAM or CRAM files held locally or in cloud object stores, or from the output directories of individual components. The latter are treated as completed stages and only downstream analyses run, so samples with existing results can be re-analysed under different configurations without re-running upstream processes such as alignment. Parameters that include or exclude named stages also allow partial analyses, such as alignment alone.

Configuration files give control down to individual tool arguments, and software environments (Section 2.4) and reference files (Section 2.5) can be replaced in the same way, so custom analyses need only specify what differs from the defaults.

### 2.3 From sequencing data to WiGiTS inputs

The oncoanalyser pipeline provides the steps and functionality that generate read alignments used by the WiGiTS toolkit (Figure 1A). Paired-end Illumina DNA FASTQ files are aligned lane by lane with BWA-MEM2 [10], and fastp [11] can partition large files for parallel alignment. Illumina tumour RNA reads are aligned from FASTQ with STAR [12] and duplicate-marked with GATK4 MarkDuplicates [13]. For libraries with UMIs, fastp or the WiGiTS fastq-tools utility appropriately processes the UMI information. The `--umi_type` parameter applies preset settings for common commercial UMI library designs, and other designs can be configured manually. Alternatively, DNA alignments produced outside oncoanalyser can be supplied as BAM or CRAM files, which is the standard route for Ultima Genomics and Roche SBX data aligned on-instrument.

All DNA alignments, whether produced by oncoanalyser or externally, are then standardised by the WiGiTS Redux tool for every supported platform before any downstream WiGiTS analysis [1]. The platform is declared with a single parameter, `--sequencing_platform`, which selects the platform-specific resource files and settings that are then passed to the WiGiTS tools that adapt their processing. Analysis modes, reference genomes and execution configuration are otherwise shared across platforms.

### 2.4 Software provisioning

Each tool is pinned to an exact Bioconda release [6] and run from the matching BioContainers image [4] under Docker, Singularity or Apptainer, or from Conda environments where requested (Figure 1C). The container or environment for any tool can be replaced through configuration.

### 2.5 Reference data provisioning

The WiGiTS tools rely on reference data comprising genome sequences, aligner indexes and tool resource files, such as annotations and panels of normals, with versions pinned by each release. These data cover the Hartwig Medical Foundation builds of GRCh37 and GRCh38, with TSO500 panel resources for GRCh37, and are distributed through Cloudflare R2 at data.oncoanalyser.com, where each version is kept as a long-lived artefact. Each resource is a named entry that configuration can redirect, so individual files, such as the driver gene panel definitions, or the reference genome itself, can be replaced.

Reference data can be provisioned in two ways. During a run, oncoanalyser determines from the samplesheet and the selected stages which files the analysis needs and retrieves only those. Alternatively, the `prepare_reference` mode stages the same files once into a directory named by release for many runs to share, and can also build BWA-MEM2, GRIDSS and STAR indexes for user-supplied custom GRCh37- or GRCh38-based assemblies.

### 2.6 Execution and provenance

As Nextflow separates workflow logic from execution, oncoanalyser can be configured to run on local machines, high-performance computing clusters and the batch services of major cloud providers, such as Amazon Web Services (AWS) Batch and Google Cloud Batch, through the corresponding Nextflow executor. Institutional configurations from nf-core/configs load automatically, and with reference data staged and containers cached the pipeline can also run offline. Processes request CPU, memory and runtime through overridable resource labels, with the settings used by Hartwig Medical Foundation documented as a starting point, and tasks terminated by the executor, for example after exceeding memory limits, are retried with larger allocations.

Every run records its provenance by retaining the command script and logs of each task with the results (Supplementary Table S2), together with run parameters, tool versions and Nextflow execution reports, and a MultiQC report [14] collates quality-control metrics and software versions for all samples, so any result can be traced to the commands, software and settings that produced it.

### 2.7 Testing and release

The oncoanalyser pipeline is tested with nf-test [15] through a stub test of the `wgts` workflow and an end-to-end test on a small simulated tumour-normal DNA and tumour RNA dataset, both checked against recorded snapshots. These run under Docker on every pull request and release, and under Conda and Singularity before each release. Version 3.0.0 is the third major release of oncoanalyser, following 1.0.0 in August 2024 and 2.0.0 in April 2025, with the first release, 0.1.0, published in September 2023. Changes in each release are recorded in the project changelog, and each release is archived on Zenodo with its own DOI.

The analysis of HCC1395 and HCC1395BL in Section 3 is the full-size test, run on AWS Batch for every release and for approved changes before release.

## 3 Reference run

To show the features in Section 2 operating on real data, we ran oncoanalyser 3.0.0 from FASTQ on the SEQC-II HCC1395 tumour-normal pair [16], the full-size test repeated for every release (Section 2.7). Evaluation of the analytical methods is in the companion preprint [1].

### 3.1 Run and data

We applied oncoanalyser to the triple-negative breast cancer cell line HCC1395 and the matched lymphoblastoid cell line HCC1395BL, derived from the same patient (CVCL_1249 [17]), which together form the tumour-normal reference pair of the SEQC-II consortium [16]. The input data comprised SEQC-II whole-genome sequencing of both cell lines [18], subsampled to mean coverages of 81-fold for the tumour and 41-fold for the normal, and whole-transcriptome sequencing of HCC1395 from an independent study (Data availability), which together constitute the oncoanalyser full-size test dataset. These data are independent of the sequencing of the same cell lines in the companion preprint [1], and differ in source material, library preparation, sequencing instruments and coverage.

The data were analysed from FASTQ with oncoanalyser 3.0.0 in `wgts` mode for the Illumina platform, using the `GRCh38_hmf` reference genome (genome data version 26.1; Hartwig Medical Foundation resource bundle 3.0.0–8) and default values for all other parameters. The analysis was run on AWS Batch, with a peak memory use of 85 GB for any single task and a total of approximately 270 CPU-hours across completed tasks, of which 82% was attributable to DNA read alignment. The complete outputs, including the MultiQC and Nextflow execution reports, are publicly available at https://nf-co.re/oncoanalyser/results/.

### 3.2 Logs, quality control and traceability

Every result of the reference run can be traced to the exact command, software and data that produced it, without re-running anything. Taking the tumour purity and ploidy reported by Purple as an example, the task’s command script gives the command and reference files, its run script the container (BioContainers hmftools-purple 4.4), and its log the tool version; the execution report then links the task to the pipeline release (3.0.0, commit 7c74c87). The same five records (Supplementary Table S2) were retained for each of the 56 completed tasks, 280 files in total, and the MultiQC report collates quality-control metrics and software versions for both samples (Figure 2).

**Figure 2.**
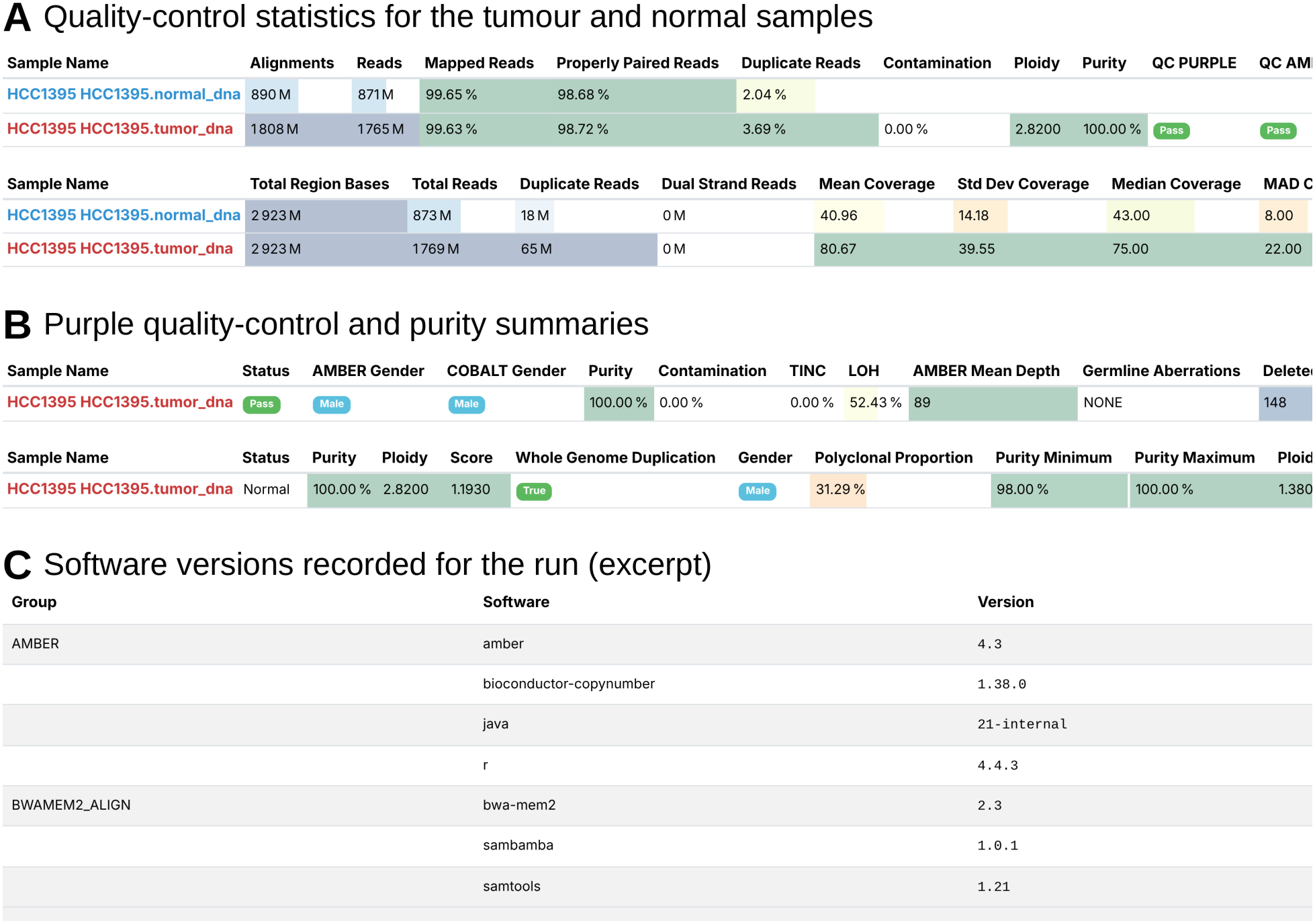
MultiQC report generated by the reference run, collating quality-control metrics and software versions for the tumour and normal samples. (A) General statistics and Bamtools coverage summary. (B) Purple quality-control and purity summaries. The male sex call reflects loss of one X chromosome in HCC1395BL. (C) Software versions (excerpt). The complete report is available with the run outputs (https://nf-co.re/oncoanalyser/results/).

### 3.3 Expected outputs of the reference run

The outputs of the run matched the expected features of HCC1395 (Table 1, Supplementary Figure S1). Purple estimated a purity of 100% and a ploidy of 2.82 with whole-genome duplication, and the run reported 40,218 somatic SNVs genome wide, compared with 39,447 in the SEQC-II high-confidence call set, which covers only high-confidence regions [16]. The biallelic *TP53* p.Arg175His hotspot variant was supported by DNA and RNA reads (77 of 81 and 652 of 671), and the germline *BRCA1* p.Arg1751* variant showed loss of the wild-type allele in the tumour (55 of 57 reads). Chord classified the tumour as BRCA1-type homologous recombination (HR) deficient (probability 0.87), which reflects past deficiency recorded in the mutation pattern, whereas a functional RAD51 assay classified HCC1395 as HR-intermediate [19]. Cuppa predicted a breast origin (97%). These results come from different stages of the same run, from alignment of DNA and RNA through variant calling to reporting, with no manual steps between them.

**Table 1.**
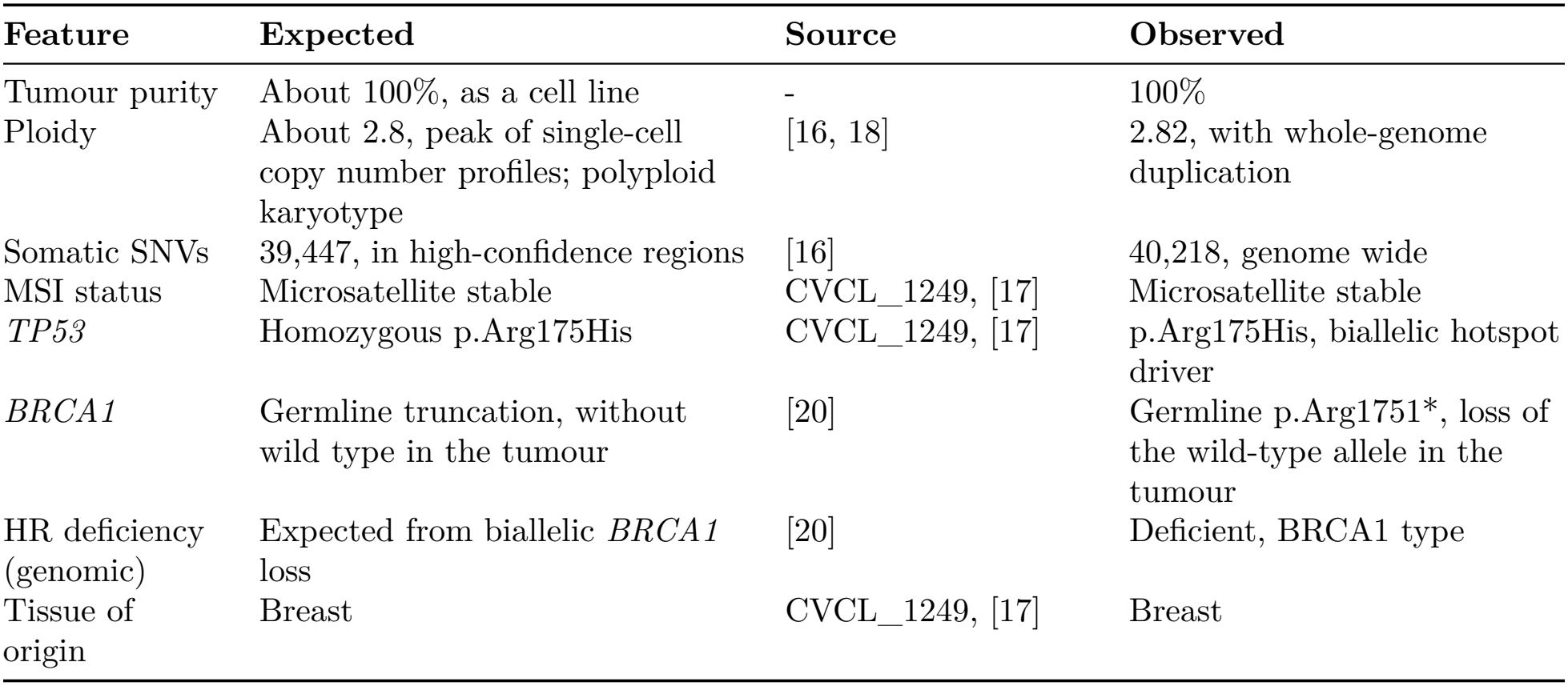
Expected and observed features of HCC1395.

## 4 Discussion

The oncoanalyser pipeline runs the complete WiGiTS analysis as a single workflow, configured through the choice of samples, mode, sequencing platform, reference genome and execution environment. Many general-purpose cancer genomics workflows let users assemble an analysis from interchangeable tools. Instead oncoanalyser provides one preconfigured analysis, and users mainly describe their data rather than select and configure tools. The HCC1395 analysis shows that one run from FASTQ completes every stage of the DNA and RNA analysis and produces the expected outputs. As it is repeated for every release, its public outputs also give users a reference for checking their own installations.

Single laboratories and large initiatives can configure the same analysis for the infrastructure they use. Every tool and resource version is fixed by the release and each run is recorded, so analyses at different sites use the same software, settings and reference data. In clinical laboratories, the fixed defaults and per-run records also support the validation and documentation required for accreditation. Changing sequencing platform alters only the platform setting and input files, not the installation, the remaining configuration or reference data management. Existing results can be reused through the entry points, which avoids recomputation when an analysis is refined or extended.

Testing, release and maintenance follow nf-core community standards, and each release updates tool versions and reference data together and is tested as a whole before it reaches users. Earlier releases and their reference data remain available, so past analyses can be repeated with the versions originally used. This work describes the pipeline and demonstrates it on Illumina cell line data. The versatility of the WiGiTS methods, and their suitability for tumour-normal and tumour-only whole-genome sequencing, targeted panels, FFPE and fresh material, and data from different sequencing platforms, on both cell line and patient samples, are described in the companion preprint [1].

## Availability and implementation

The pipeline is released under the MIT licence, and the WiGiTS tools under GPL-3.0. Source code is available at https://github.com/nf-core/oncoanalyser and documentation at https://nf-co.re/oncoanalyser. The WiGiTS source code is available at https://github.com/hartwigmedical/hmftools. The oncoanalyser 3.0.0 release is archived at https://doi.org/10.5281/zenodo.22224821, and all releases at https://doi.org/10.5281/zenodo.15189386.

## Data availability

The HCC1395 and HCC1395BL whole-genome sequencing data are from the SEQC-II consortium [18] (NCBI SRA study SRP162370, runs SRR7890856 for HCC1395 and SRR7890859, SRR7945633, SRR7945634 and SRR7945663 for HCC1395BL), and the HCC1395 whole-transcriptome sequencing data are from NCBI SRA study SRP022140 (run SRR892423). The subsampled FASTQ files and samplesheet used are part of the nf-core test datasets (https://github.com/nf-core/test-datasets/tree/oncoanalyser). The SEQC-II reference call set used for comparison is release v1.2.1 (high-confidence_sSNV_in_HC_regions_v1.2.1.vcf.gz), available from the NCBI FTP site (https://ftp-trace.ncbi.nlm.nih.gov/ReferenceSamples/seqc/Somatic_Mutation_WG/release/). All outputs of the analysis in Section 3, produced by the oncoanalyser 3.0.0 full-size test, are available at https://nf-co.re/oncoanalyser/results/.

## Supplementary material

Supplementary Table S1. Tools run by oncoanalyser, indicating those that belong to the WiGiTS toolkit, with their function, analysis modes and versions.

Supplementary Table S2. Structure of the oncoanalyser output directory, with the tool producing each directory and its main contents.

Supplementary Figure S1. Selected pages of the Orange report from the oncoanalyser 3.0.0 analysis of HCC1395 and HCC1395BL (Section 3), with the main components annotated.

## Acknowledgements

We thank the nf-core community for the framework, standards and tooling on which oncoanalyser is built. We thank Edwin Cuppen for comments on the manuscript.

## Use of generative AI

Claude (Opus 5.5) was used to assist with language editing and checking the manuscript.

## References

[1] Priestley, P., Shale, C., Watts, S., Garrety, T., van Toledo, J., Schoonderwoerd, J., Cao, J., Cooper, M., Dentro, S., Hassaine, R., Jones, R., Koetsier, D., Lavers, T., Lee, H. W., Mendeville, M., Nguyen, L., van Beek, D., van Dijk, E., van der Pol, Y., … Cuppen, E. (2026). Integrated open-source tools for comprehensive, platform-agnostic cancer genome analysis with oncoanalyser [Preprint submitted]. bioRxiv.

[2] Roy, S., Coldren, C., Karunamurthy, A., Kip, N. S., Klee, E. W., Lincoln, S. E., Leon, A., Pullambhatla, M., Temple-Smolkin, R. L., Voelkerding, K. V., Wang, C., & Carter, A. B. (2018). Standards and guidelines for validating next-generation sequencing bioinformatics pipelines: A joint recommendation of the Association for Molecular Pathology and the College of American Pathologists. The Journal of Molecular Diagnostics, 20 (1), 4–27. 10.1016/j.jmoldx.2017.11.003

[3] Glatard, T., Lewis, L. B., Ferreira da Silva, R., Adalat, R., Beck, N., Lepage, C., Rioux, P., Rousseau, M.-E., Sherif, T., Deelman, E., Khalili-Mahani, N., & Evans, A. C. (2015). Reproducibility of neuroimaging analyses across operating systems. Frontiers in Neuroinformatics, 9, 12. 10.3389/fninf.2015.00012

[4] da Veiga Leprevost, F., Grüning, B. A., Alves Aflitos, S., Röst, H. L., Uszkoreit, J., Barsnes, H., Vaudel, M., Moreno, P., Gatto, L., Weber, J., Bai, M., Jimenez, R. C., Sachsenberg, T., Pfeuffer, J., Vera Alvarez, R., Griss, J., Nesvizhskii, A. I., & Perez-Riverol, Y. (2017). BioContainers: An open-source and community-driven framework for software standardization. Bioinformatics, 33 (16), 2580–2582. 10.1093/bioinformatics/btx192

[5] Di Tommaso, P., Chatzou, M., Floden, E. W., Barja, P. P., Palumbo, E., & Notredame, C. (2017). Nextflow enables reproducible computational workflows. Nature Biotechnology, 35 (4), 316–319. 10.1038/nbt.3820

[6] Grüning, B., Dale, R., Sjödin, A., Chapman, B. A., Rowe, J., Tomkins-Tinch, C. H., Valieris, R., & Köster, J. (2018). Bioconda: Sustainable and comprehensive software distribution for the life sciences. Nature Methods, 15 (7), 475–476. 10.1038/s41592-018-0046-7

[7] Ewels, P. A., Peltzer, A., Fillinger, S., Patel, H., Alneberg, J., Wilm, A., Garcia, M. U., Di Tommaso, P., & Nahnsen, S. (2020). The nf-core framework for community-curated bioinformatics pipelines. Nature Biotechnology, 38 (3), 276–278. 10.1038/s41587-020-0439-x

[8] Langer, B. E., Amaral, A., Baudement, M.-O., Bonath, F., Charles, M., Chitneedi, P. K., Clark, E. L., Di Tommaso, P., Djebali, S., Ewels, P. A., Eynard, S., Fellows Yates, J. A., Fischer, D., Floden, E. W., Foissac, S., Gabernet, G., Garcia, M. U., Gillard, G., Gundappa, M. K., … The nf-core community. (2025). Empowering bioinformatics communities with Nextflow and nf-core. Genome Biology, 26 (1), 228. 10.1186/s13059-025-03673-9

[9] Hartwig Medical Foundation. (2026). WiGiTS: genome and transcriptome analysis tools for cancer research and diagnostics [Computer software]. https://github.com/hartwigmedical/hmftools

[10] Vasimuddin, Md., Misra, S., Li, H., & Aluru, S. (2019). Efficient architecture-aware acceleration of BWA-MEM for multicore systems. 2019 IEEE International Parallel and Distributed Processing Symposium (IPDPS), 314–324. 10.1109/IPDPS.2019.00041

[11] Chen, S., Zhou, Y., Chen, Y., & Gu, J. (2018). fastp: An ultra-fast all-in-one FASTQ preprocessor. Bioinformatics, 34 (17), i884–i890. 10.1093/bioinformatics/bty560

[12] Dobin, A., Davis, C. A., Schlesinger, F., Drenkow, J., Zaleski, C., Jha, S., Batut, P., Chaisson, M., & Gingeras, T. R. (2013). STAR: Ultrafast universal RNA-seq aligner. Bioinformatics, 29 (1), 15–21. 10.1093/bioinformatics/bts635

[13] Van der Auwera, G. A., & O’Connor, B. D. (2020). Genomics in the cloud: Using Docker, GATK, and WDL in Terra (1st ed.). O’Reilly Media.

[14] Ewels, P., Magnusson, M., Lundin, S., & Käller, M. (2016). MultiQC: Summarize analysis results for multiple tools and samples in a single report. Bioinformatics, 32 (19), 3047–3048. 10.1093/bioinformatics/btw354

[15] Forer, L., & Schönherr, S. (2025). Improving the reliability, quality, and maintainability of bioinformatics pipelines with nf-test. GigaScience, 14, giaf130. 10.1093/gigascience/giaf130

[16] Fang, L. T., Zhu, B., Zhao, Y., Chen, W., Yang, Z., Kerrigan, L., Langenbach, K., De Mars, M., Lu, C., Idler, K., Jacob, H., Zheng, Y., Ren, L., Yu, Y., Jaeger, E., Schroth, G. P., Abaan, O. D., Talsania, K., Lack, J., … Zheng, Y. (2021). Establishing community reference samples, data and call sets for benchmarking cancer mutation detection using whole-genome sequencing. Nature Biotechnology, 39 (9), 1151–1160. 10.1038/s41587-021-00993-6

[17] Bairoch, A. (2018). The Cellosaurus, a cell-line knowledge resource. Journal of Biomolecular Techniques, 29 (2), 25–38. 10.7171/jbt.18-2902-002

[18] Zhao, Y., Fang, L. T., Shen, T., Choudhari, S., Talsania, K., Chen, X., Shetty, J., Kriga, Y., Tran, B., Zhu, B., Chen, Z., Chen, W., Wang, C., Jaeger, E., Meerzaman, D., Lu, C., Idler, K., Ren, L., Zheng, Y., … Xiao, W. (2021). Whole genome and exome sequencing reference datasets from a multi-center and cross-platform benchmark study. Scientific Data, 8 (1), 296. 10.1038/s41597-021-01077-5

[19] Meijer, T. G., Martens, J. W. M., Prager-van der Smissen, W. J. C., Verkaik, N. S., Beaufort, C. M., van Herk, S., Robert-Finestra, T., Hoogenboezem, R. M., Ruigrok-Ritstier, K., Paul, M. W., Gribnau, J., Bindels, E. M. J., Kanaar, R., Jager, A., van Gent, D. C., & Hollestelle, A. (2024). Functional homologous recombination (HR) screening shows the majority of BRCA1/2-mutant breast and ovarian cancer cell lines are HR-proficient. Cancers, 16 (4), 741. 10.3390/cancers16040741

[20] Schröder-Heurich, B., Bogdanova, N., Wieland, B., Xie, X., Noskowicz, M., Park-Simon, T.-W., Hillemanns, P., Christiansen, H., & Dörk, T. (2014). Functional deficiency of NBN, the Nijmegen breakage syndrome protein, in a p.R215W mutant breast cancer cell line. BMC Cancer, 14 (1), 434. 10.1186/1471-2407-14-434

