## Supplementary material for "nf-core/oncoanalyser: a Nextflow pipeline for comprehensive cancer DNA and RNA analysis"


#### Supplementary Table S1. Tools run by oncoanalyser

Tools are listed in the order of Figure 1A. Modes indicate the analysis modes in which each tool runs: W, `wgts`; T, `targeted`; P, `purity_estimate`. Versions are those pinned by the 3.0.0 release.

| Tool | WiGiTS | Function in oncoanalyser | Modes | Version |
| --- | --- | --- | --- | --- |
| fastp | - | Splits large DNA FASTQ files for parallel alignment, and moves UMIs into read headers | W, T, P | 0.23.4 |
| fastq-tools | Yes | Moves UMIs into read headers, as an alternative to fastp for DNA and the only option for RNA | W, T | 1.0 |
| BWA-MEM2 | - | Aligns DNA reads to the reference genome, lane by lane | W, T, P | 2.3 |
| STAR | - | Aligns tumour RNA reads to the reference genome | W, T | 2.7.3a |
| GATK4 MarkDuplicates | - | Marks duplicate reads in RNA alignments | W, T | 4.6.1.0 |
| Redux | Yes | Processes all DNA alignments, including duplicate marking, UMI collapsing, unmapping of problematic regions and platform-specific standardisation; models microsatellite jitter and base quality | W, T, P | 2.0.5 |
| Bamtools | Yes | Computes DNA alignment metrics, including coverage, fragment length and flag counts | W, T | 1.6.1 |
| Sage | Yes | Calls somatic and germline SNVs, MNVs and small indels, and visualises driver variants | W, T | 5.0.2 |
| Pave | Yes | Annotates small variants with transcript and coding effects | W, T | 1.9 |
| Esvee | Yes | Calls structural variants from read support and breakend assembly | W, T | 2.0.1 |
| Amber | Yes | Computes B-allele frequencies at heterozygous sites | W, T, P* | 4.3 |
| Cobalt | Yes | Computes GC-normalised read depth ratios | W, T, P* | 3.0 |

| **Tool** | **WiGiTS** | **Function in oncoanalyser** | **Modes** | **Version** |
|---|---|---|---|---|
| Purple | Yes | Estimates purity, ploidy and copy number; annotates variants with copy number; reports somatic and germline drivers | W, T | 4.4 |
| Isofox | Yes | Quantifies gene and transcript expression and calls novel splice junctions and RNA fusions | W, T | 2.0.1 |
| Sage append | Yes | Appends read evidence from additional samples to existing small variant calls (tumour RNA in `wgts` and `targeted`, longitudinal samples in `purity_estimate`) | W, T, P | 5.0.2 |
| Linx | Yes | Clusters and annotates structural variants, calls fusions and disruptions, and plots driver clusters | W, T | 2.3.1 |
| Peach | Yes | Calls pharmacogenomic haplotypes from germline variants | W, T | 2.0.0 |
| Lilac | Yes | Types HLA class I and II alleles and reports allele-specific copy number and somatic mutations | W, T | 2.0 |
| Cider | Yes | Identifies IG and TCR CDR3 sequences and estimates their abundance | W, T | 1.2 |
| Chord | Yes | Predicts homologous recombination deficiency | W | 2.1.2 |
| Sigs | Yes | Fits COSMIC v2 mutational signatures to somatic SNVs | W | 1.2.1 |
| Teal | Yes | Estimates telomere length and detects telomeric rearrangements | W | 1.4 |
| VIRUSBreakend | - | Detects viral sequences and their integration sites in tumour DNA | W | 2.13.2 (GRIDSS) |
| VirusInterpreter | Yes | Annotates and interprets VIRUSBreakend calls | W | 1.7.2 |
| Cuppa | Yes | Predicts tissue of origin from DNA and RNA features | W | 2.5.1 |
| Neo | Yes | Predicts neoepitopes from point mutations, indels and fusions, scored with RNA expression where available | W | 1.3 |
| Wisp | Yes | Estimates tumour fraction in a longitudinal sample using variants and copy number from a primary analysis of the same patient | P | 1.3.1 |
| Orange | Yes | Integrates the key results of all tools into a PDF report and a JSON file | W, T | 5.0.1 |
| Qsee | Yes | Summarises sequencing and variant calling quality-control metrics | W, T | 1.0 |
| MultiQC | - | Collates quality-control metrics and software versions for all samples into one report | W, T | 1.35 |

*Amber and Cobalt run in `purity_estimate` only for whole-genome data.

### Supplementary Table S2. Structure of the oncoanalyser output directory

Results are written to the directory given by `--outdir`. Each analysis group from the samplesheet (`group_id`) has its own directory containing one subdirectory per tool, and run-level information is written alongside. The layout below is for a `wgts` analysis of a tumour-normal pair with tumour RNA; directories for tools that do not run in a given mode are absent.

```
results/
├── <group_id>/
│   ├── alignments/
│   ├── amber/
│   ├── bamtools/
│   ├── chord/
│   ├── cider/
│   ├── cobalt/
│   ├── cuppa/
│   ├── esvee/
│   ├── isofox/
│   ├── lilac/
│   ├── linx/
│   ├── neo/
│   ├── orange/
│   ├── pave/
│   ├── peach/
│   ├── purple/
│   ├── qsee/
│   ├── sage/
│   ├── sage_append/
│   ├── sigs/
│   ├── teal/
│   ├── virusbreakend/
│   └── virusinterpreter/
├── <further group_id directories>/
├── logs/
├── multiqc_report.html
└── pipeline_info/
```

| Path | Produced by | Main contents |
| --- | --- | --- |
| <group_id>/alignments/ | Redux; GATK4 MarkDuplicates | Processed DNA alignments (BAM and index) with base quality recalibration, duplicate frequency and microsatellite jitter data; duplicate-marked RNA alignments |
| <group_id>/bamtools/ | Bamtools | Per-sample coverage, exon and gene coverage, fragment length and flag count metrics |
| <group_id>/sage/ | Sage | Somatic and germline small variant VCFs; driver variant visualisations |

| **Path** | **Produced by** | **Main contents** |
| --- | --- | --- |
| <group_id>/pave/ | Pave | Somatic and germline small variant VCFs annotated with transcript and coding effects |
| <group_id>/esvee/ | Esvee | Somatic, germline and unfiltered structural variant VCFs; breakend, assembly and alignment tables |
| <group_id>/amber/ | Amber | B-allele frequencies, segmentation, contamination estimate and germline homozygous regions |
| <group_id>/cobalt/ | Cobalt | GC-normalised read depth ratios and segmentation |
| <group_id>/purple/ | Purple | Purity and ploidy, copy number segments, gene and arm copy number, small and structural variant VCFs annotated with copy number, somatic and germline driver catalogues, QC status and plots |
| <group_id>/sage_append/ | Sage append | Small variant VCFs with read evidence appended from RNA or longitudinal samples |
| <group_id>/linx/ | Linx | Structural variant clusters, links, breakends, fusions, disruptions and driver catalogue; cluster plots |
| <group_id>/isofox/ | Isofox | Gene and transcript fragment counts, novel splice junctions, retained introns and RNA fusions |
| <group_id>/lilac/ | Lilac | HLA allele calls with allele-specific copy number, somatic mutations and QC |
| <group_id>/cider/ | Cider | Annotated IG and TCR CDR3 sequences and locus statistics |
| <group_id>/peach/ | Peach | Pharmacogenomic haplotype calls and QC |
| <group_id>/chord/ | Chord | Homologous recombination deficiency prediction and mutation contexts |
| <group_id>/sigs/ | Sigs | Mutational signature allocations |
| <group_id>/teal/ | Teal | Telomere length estimates and telomeric rearrangements |
| <group_id>/virusbreakend/ | VIRUSBreakend | Viral integration sites and summary |
| <group_id>/virusinterpreter/ | VirusInterpreter | Annotated and interpreted viral calls |
| <group_id>/cuppa/ | Cuppa | Tissue of origin predictions, input features and visualisation |
| <group_id>/neo/ | Neo | Neoepitope candidates, annotated RNA fusions and peptide scores |
| <group_id>/qsee/ | Qsee | Quality-control status, visualisation data and PDF report |
| <group_id>/orange/ | Orange | Integrated report (PDF) and the same results in machine-readable form (JSON) |
| logs/ | Nextflow | For every task, the command script with tool arguments, the Nextflow launch wrapper, standard output, standard error and the combined log, organised by analysis group |
| multiqc_report.html | MultiQC | Quality-control metrics and software versions for all samples in the run |

| **Path** | **Produced by** | **Main contents** |
| --- | --- | --- |
| `pipeline_info/` | Nextflow | Execution report, timeline, trace and workflow diagram; the parameters used (JSON); software versions used by each process (YAML) |

### Supplementary Figure S1. Selected pages of the HCC1395 Orange report

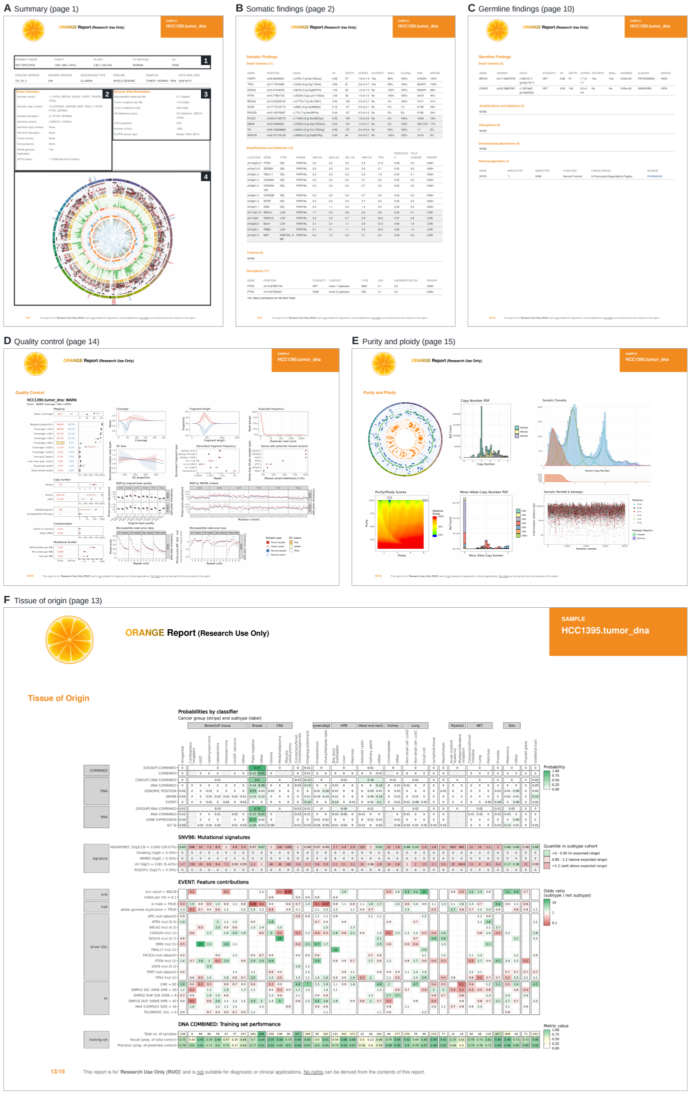



**Supplementary Figure S1.** Selected pages of the Orange report from the analysis of real sequencing data from HCC1395 and HCC1395BL (Section 3), produced by oncoanalyser 3.0.0 in `wgts` mode from whole-genome sequencing of both cell lines and whole-transcriptome sequencing of HCC1395. Orange integrates the key results of the WiGiTS tools into one document for each tumour sample; page numbers refer to the 15-page report. (A) Summary page. (1) Sample overview: purity and ploidy with their ranges, fit method and overall QC status, followed by pipeline version, genome version, sequencing type, sample design and date of analysis. (2) Driver summary: counts of somatic and germline driver events by type with the affected genes, fusion drivers, viral presence, whole-genome duplication and *DPYD* pharmacogenomic status. (3) Genome-wide biomarkers: microsatellite status, tumour mutational burden and load, homologous recombination deficiency score and type, loss of heterozygosity proportion, number of structural variants and the Cuppa tissue of origin prediction. (4) Circos plot of somatic small variants, copy number, B-allele frequency and structural variants, with driver genes labelled. (B) Somatic findings: driver small variants with allele frequency, depth, copy number, hotspot status, biallelic and clonal likelihood and RNA support, including *TP53* p.Arg175His, then amplifications and deletions, fusions and the first disruptions. (C) Germline findings: the pathogenic *BRCA1* p.Arg1751* variant with loss of the wild-type allele in the tumour, germline copy number events and disruptions, and pharmacogenomic haplotypes. (D) Quality control: tumour and normal sample metrics, including coverage, fragment length, GC bias, base quality recalibration and microsatellite error rates, set against cohort ranges. (E) Purity and ploidy: Purple model fit, copy number and minor allele copy number distributions, somatic clonality and rainfall plot. (F) Tissue of origin: Cuppa probabilities from DNA and RNA classifiers by cancer subtype, with mutational signature and feature contributions and the training set performance of each classifier. Pages not shown cover the remaining disruptions, mutational signature allocations, structural driver plots, immunology and RNA findings. All outputs of this analysis are available at https://nf-co.re/oncoanalyser/results/.
